# Herbicide-binding determinants of *Amaranthus palmeri* ALS explain the selectivity of field resistance mutations

**DOI:** 10.64898/2026.12.08.772072

**Authors:** Alfredo Manicardi, Rafa Ruiz-Partida, Joel Torra Farrè, Jorge Lozano-Juste

## Abstract

Acetolactate synthase (ALS) inhibitors are widely used herbicides, but their efficacy is increasingly affected by the evolution of target-site resistance in invasive weed species such as *Amaranthus palmeri*. In this study, five field-derived *A. palmeri* ALS variants (P197T, A282D, W574L, A282D_W574L, and S653I) are analyzed using biochemical assays and structural modelling. *In vitro* dose-response assays against five ALS-inhibitor classes showed that W574L conferred resistance across all herbicide classes, whereas other substitutions are determinants of specific resistance patterns. Structural modelling and molecular docking suggested that these mutations modify key interactions within the herbicide-binding pocket explaining selectivity. ApALS_S653I strongly reduced catalytic activity despite retaining the ability to oligomerize. Modelling suggested that S653I disrupts the S653–R377 hydrogen bond, potentially affecting FAD positioning and catalytic activity. This work expands the functional characterization on *A. palmeri* resistance to ALS-inhibitors and provides information to develop improved control strategies to manage invasive herbicide resistant weed populations.

## INTRODUCTION

Herbicides have been a valuable tool for preventing weed competition in crops over the past 80 years. Thanks to their high efficiency and relative low cost, they have been widely used as the only weed management practice, especially in extensive crop production, imposing high selection pressures on weed populations^1,2^. Consequently, resistance is now spreading within all 27 herbicide mode of action (MoAs) through different weed species ^2^. Weeds are the most damaging biotic constraint on crop production worldwide, accounting for about 34% of the potential yield loss of major field crops, roughly twice the loss attributable to animal pests or to pathogens ^3^. Chemical control keeps actual losses close to 10% in corn and 8% in soybean, but in its absence uncontrolled weeds would reduce corn and soybean yields by 50% and 52% ^4,5^. Among all the herbicides globally registered, those targeting the enzyme acetolactate synthase (ALS) represent the largest group with a total of 54 herbicides molecules currently registered (Group 2, HRAC classification https://hracglobal.com/tools/2024-hrac-global-herbicide-moa-classification). Group 2 comprises six different chemical families, with sulfonylureas (SUs) and imidazolinones (IMIs) being the first to enter the market in 1982. These were subsequently followed by triazolopyrimidines (TPs), pyrimidinylbenzoates (PYBs), sulfonanilides (SUs), and sulfonylamino-carbonyl-triazolinones (SCTs) ^6,7^.

ALS protein is a FAD-, thiamine diphosphate (ThDP)-, and Mg²⁺-dependent enzyme that catalyzes the first step in the biosynthesis of branched-chain amino acids (valine, leucine, and isoleucine) in plants^8,9^. Native plant ALS functions as a dimer of catalytic subunits of approximately 58–66 kDa ^10^. In *Arabidopsis thaliana*, the complete protein complex adopts a dodecameric architecture in which the regulatory subunits form a core onto which the catalytic dimers are anchored, adopting the shape of a Maltese cross ^11^. The active site forms at the interface between two monomers of the catalytic dimer, where residues from both subunits contribute to the binding of cofactors and substrate ^12,13^. Substrate can access the catalytic center via a prominent tunnel that connects the protein surface to the active site, which is formed at the interface of the catalytic dimer. Structurally, the catalytic subunit functions as a dimer harboring ThDP, a divalent metal cation, FAD, and two bound oxygen molecules as cofactors ^14,15^.

ALS-inhibitors cause plant death by a double lethal effect. The first involves the direct inhibition of the enzyme by blocking the access of pyruvate to the ALS active site ^16^. This inhibition prevents the synthesis of amino acids leading to a deficiency of proteins and overall plant metabolism ^16,17^. A second effect involves oxidative reactions of the cofactors ThDP and FAD, through time-dependent inhibition, which persist beyond herbicide-binding pocket dissociation, and does not strictly correlated with herbicide affinity ^14,18,19^. While some chemical families, such as the sulfonylureas, derive their potency from high binding site affinity, others like the pyrimidinyl benzoates, exhibit greater accumulative inhibition regardless of their lower affinity for ALS binding site ^20^.

Just a decade after their introduction in the global market, the extensive use of ALS inhibitors induced the evolution of resistant weed species^21^. The first reported case was a *Bassia scoparia* population resistant to the SU chlorsulfuron in Australia ^22^, and since then, resistance to this mode of action (MoA) has spread among over 178 weed species worldwide being the most affected MoA by herbicide resistance ^23^. Resistance to ALS-inhibiting herbicides primarily involves mutations in the *ALS* gene that alters enzyme structure, preventing herbicide from binding the enzyme^24^. The herbicide binding site in ALS involves several conserved protein regions, primarily focusing on eight amino acids: A122, P197, A205, D376, R377, W574, S653 and G654. All these residues are situated in the substrate access channel or the catalytic pocket of ALS, serving as herbicide anchors ^25–27^. Mutations conferring herbicide resistance in weeds primarily affect one or more of these residues, and among these, mutations involving proline 197 (P197), and tryptophan 574 (W574) are the most widespread in resistant weed populations, as they can confer high resistance to a wide range of ALS-inhibitors ^23,28–30^.

Among the different weed species who have evolved resistance to ALS-inhibiting herbicides, *Amaranthus palmeri* (*A. palmeri*) S. Wats is one of the most difficult to control ^31,32^. It is a highly aggressive, annual weed species native to the southwestern United States, which has become a serious concern in global agriculture due to its capacity to develop resistance to different herbicide MoAs ^33–37^. *A. palmeri* is a dioecious and obligate outcrossing species, which enhances genetic variability and enables rapid adaptation to different environmental pressure, including herbicides application ^38–40^. *A. palmeri* is an invasive species in Europe, threatening local agriculture, and Spain is one of the most affected countries ^41^. Over the last few years several Spanish populations of this weed species have been characterized for their resistance to SUs and IMIs, exhibiting different single point mutations in ALS residues such as: P197S, D376E, P197T, A282D, W574L, and S653I among others ^42,43^.

In recent decades very few novel herbicide MoAs have been developed. Additionally, the new European Green Deal aims for a 50% reduction in chemical and hazardous pesticide use by 2030, potentially decreasing chemical solutions for weed control (The European Green Deal, COM (2019) 640 final, 2019). Comprehensive analysis of different ALS mutations in combination with herbicides, has been extremely helpful to understand the mechanism of resistance. However, just a limited number of ALS mutations and herbicides have been studied to date. It is necessary to implement biochemical analysis on a wider number of ALS point mutations and ALS-inhibitors, importantly on weed species such as *A. palmeri*, to help the design of next generation ALS-inhibiting herbicides and management practices.

In this study, six different recombinant ALS proteins derived from *A. palmeri* herbicide resistant populations found in the field (wild-type, P197T, A282D, A282D_W574L, W574L, S653I), have been selected for comprehensive analysis, and their resistant mechanisms have been analyzed with an *in vitro* dose response test in combination with five different ALS herbicide classes. Additionally, the structural determinants conferring herbicide selectivity have been studied by structural modelling and ligand docking.

Overall, this work aims to (i) clone, express and purify recombinant active ApALS proteins carrying resistance-associated mutations identified in the field; (ii) study the effect of five major classes of ALS-inhibiting herbicides on the enzymatic activity of the different ApALS resistant variants; (iii) identify molecular determinants underlying their herbicide selectivity using protein modelling and docking simulations.

## MATERIALS AND METHODS

### Reagents and Herbicides

All specialized reagents and kits were used according to manufacturer specifications. These include PCR enzyme Phusion high-fidelity DNA polymerase kit (Thermo Scientific, Waltham, MA, USA), the QIAquick PCR Purification Kit (Qiagen, Hilden, Germany) and the GelPure kit (NYZtech, Lisbon, Portugal). Site-directed mutagenesis was performed using the QuikChange Lightning Site-Directed Mutagenesis Kit (Agilent Technologies™, Santa Clara, CA, USA). All herbicides and cofactors (ThDP and FAD) used in this work were of analytical grade and used without further purification. Five distinct chemical classes of ALS-inhibitor herbicides were used to assess their inhibitory effects on ApALS recombinant proteins: imazamox (PESTANAL^®^, Merck KGaA, Darmstadt, Germany), thifensulfuron-methyl (TCI Co., Tokyo, Japan), flucarbazone (PESTANAL^®^, Merck KGaA, Darmstadt, Germany), bispyribac sodium salt (PESTANAL^®^, Merck KGaA, Darmstadt, Germany), and florasulam (Honeywell Fluka™, Charlotte, North Carolina, USA).

### Cloning of ApALS and ApALS variants

The *A. palmeri* ALS gene sequence was obtained from the NCBI database (GenBank: ASL69937.1) The ApALS sequence was codon-optimized to eliminate internal restriction sites and enhance expression in *Escherichia coli*. The optimized sequence was synthesized as gblock (IDT). The *ApALS* gene amplification was carried out by PCR (Tables S1 and S2) and cloned in pETM11 using *NcoI* and *HindIII* restriction sites. The different *ApALS* mutant versions were generated using an *in vitro* site-directed mutagenesis kit (QuikChange Lightning Site-Directed Mutagenesis Kit, Agilent Technologies, Santa Clara, USA). The introduced mutations are listed as follows with the desired nucleotide change reported in parenthesis: ApALS_P197T (CCT > ACT), ApALS_A282D (GCT > GAT), ApALS_W574L (TGG > TTG), ApALS_S653I (AGT > ATT) and ApALS_A282D_W574L. Cloning reactions were verified by Sanger sequencing. Amino acid number referred to *Arabidopsis thaliana* ALS sequence (PDB: 3E9Y ^44^).

### Protein purification

All the ApALS versions were transformed into *E. coli* Rosetta2. Cells were grown in Terrific Broth at 30 °C to an OD_600_ of 0.6 and maintained at 16 °C for 16 h after induction with 100 μM IPTG. Protein extraction was performed throw sonication and clarification of the bacterial culture in binding buffer (50 mM Tris-HCl pH 8.0, 10 mM MgCl_2_, 150 mM NaCl, 1 mM DTT, 10 mM Imidazole, 10% glycerol). His-tagged recombinant proteins were purified by Ni-NTA affinity chromatography, using binding buffer with 250 mM imidazole for protein elution. Protein integrity was checked via SDS-PAGE. Samples were stored at −80 °C. Buffer composition and detailed purification procedures are provided in the Supporting Information.

### Size exclusion chromatography

A solution of 0.6 µg/µl of protein was loaded onto a 10/300 GL Superdex 200 increase column and eluted with 50 mM Hepes pH 7.5, 150 mM NaCl, 5 mM MgCl_2_ and 2 mM TCEP buffer at a flow rate of 0.4 ml/min. Molecular marker profile was obtained from the SEC elution profile of a protein mix (indicated in Figure 3B) at 0.6 µg/µl performed in similar conditions.

### In vitro dose response with ALS-inhibitors

ALS inhibition was evaluated using the colorimetric Westerfeld method^45^ with modifications. Recombinant proteins (0.5 µM) were incubated at 30 °C with analytical-grade herbicides (imazamox, thifensulfuron-methyl, flucarbazone, bispyribac-Na, and florasulam) in a reaction buffer containing 200 mM pyruvate, 2 mM ThDP, and 200 µM FAD. The reaction was terminated with 10% H_2_SO_4_, and acetolactate was converted to acetoin at 60 °C. Acetoin was quantified at 525 nm following color development with α-naphthol and creatine. IC_50_ values were determined by fitting data to a three-parameter logistic curve using GraphPad Prism v. 10.2.1. Detailed reaction volumes and colorimetric protocols are provided in the Supporting Information.

### Structural modelling and docking of ApALS proteins

Three-dimensional model of wild-type ApALS (GenBank: ASL69937.1^41^) was constructed by homology modeling via SWISS-MODEL using *A. thaliana* templates (PDB: 3E9Y). Molecular docking of five ALS-inhibitors was performed using Glide (Schrödinger Release 2024-2) to characterize herbicide-binding interactions with ApALS model. Specific modeling parameters and docking protocols are described in the Supporting Information.

## RESULTS

### Field-derived herbicide resistance mutations map to the ApALS substrate access channel

In the last decades, *A. palmeri* populations resistant to ALS herbicides have been reported multiple times across Europe, especially in the mediterranean regions of Israel, Italy, Turkey and Spain^41^ (Figure 1A). In particular, we have identified the causal mutations in ten different *A. palmeri* resistant populations found in corn fields (*Zea mays*) and roadsides in different Spanish regions^42,43,46^ (Fig1B). These mutations produce the amino acid changes P197T, A282D, W574L, S653I and A282D_W574L (Figure 1B). Mapping the corresponding amino acid changes to the ALS crystal structure positions most of the causal mutations at the active site access tunnel of the ALS enzyme (Figure 1C, D), with the exception of A282D which is located far from the catalytic pocket (Figure 1C). ALS forms homodimers, with each catalytic site formed at the interface between two monomers. The active site, containing ThDP, lies at the bottom of a deep channel that provides substrate access to the catalytic center (Fig1D). ALS-inhibiting herbicides bind within this access channel, where key resistance residues such as Pro197, Trp574, and Ser653 shape the herbicide-binding pocket (Figure 1C,D).

**Figure 1.**
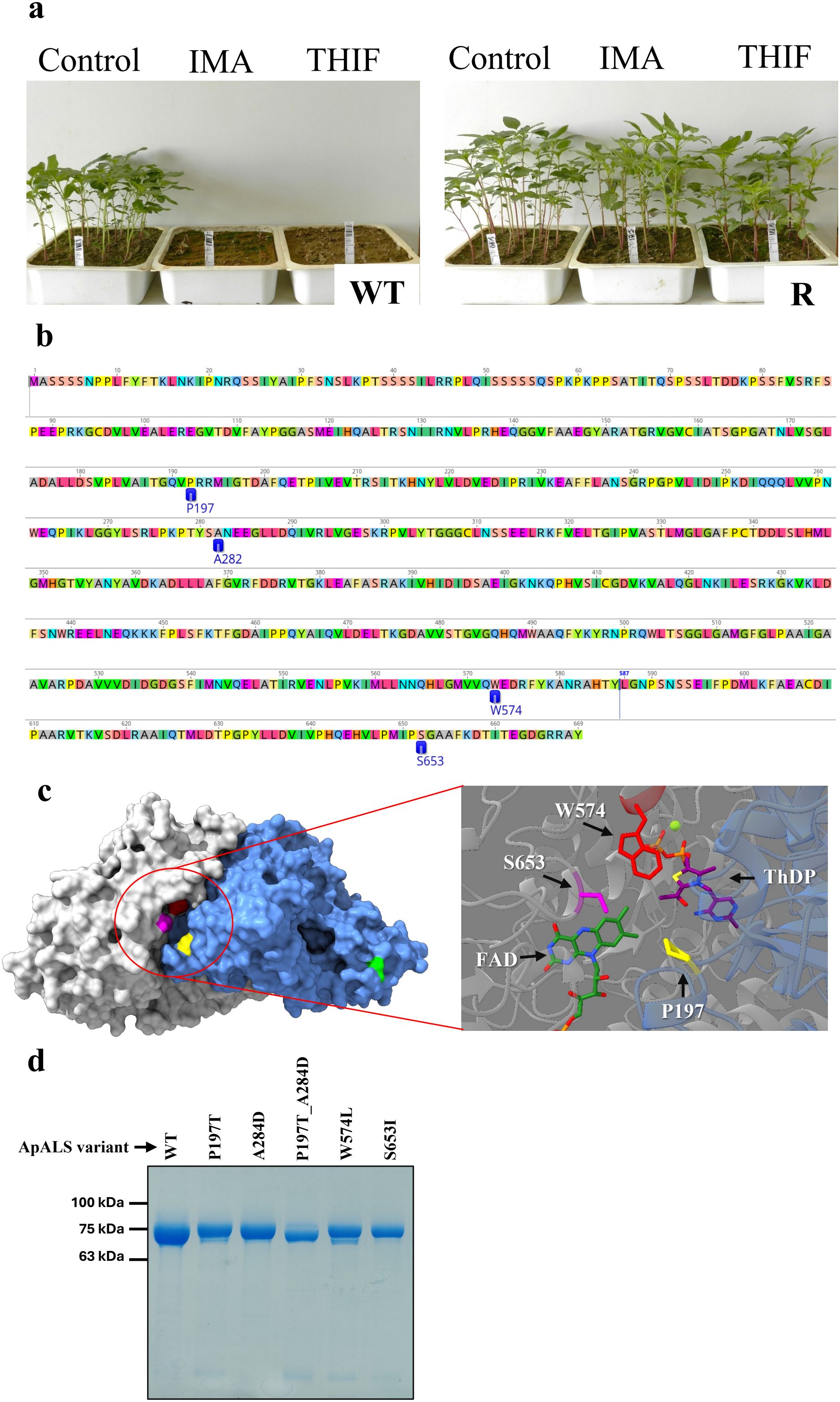
ALS resistance mutations identified in field populations of *Amaranthus palmeri* and purification of the corresponding recombinant enzymes. (a) Representative response of a susceptible wild-type (WT) and an ALS-inhibitor-resistant (R) *A. palmeri* population found in the field to imazamox (IMA; Tuareg®, DuPont^TM^, 40 g a.i. L^−1^) and thifensulfuron-methyl (THIF; Harmony 50 SX, DuPont^TM^, 500 g a.i. kg^−1^); untreated plants (Control) are included for each population. Herbicides were applied at 4-5 leaves stage and plants were photographed 28 days after treatment. (b) Amino acid sequence of ApALS (GenBank ASL69937.1) colored by residue type; blue flags indicate the four positions mutated in the resistant populations analyzed in this work (P197, A282, W574 and S653). Residue numbering refers to the *A. thaliana* ALS sequence (PDB 3E9Y). (c) AtALS protein structure (PDB) highlighting the location of the amino acid changes in the catalytic dimer. Left, molecular surface of the homodimer with the two monomers in white and blue and the mutated residues in color (P197 yellow, A282, green, W574 red, S653 pink); right, close-up of the substrate access channel showing the cofactors FAD (dark green) and ThDP (purple), and residues P197, W574 and S653. (d) Coomassie-stained SDS-PAGE of the purified recombinant ApALS variants; lanes from left to right: WT, P197T, A284D, P197T_A284D, W574L and S653I. Molecular mass markers (kDa) are indicated on the left.

### Herbicide selectivity for ApALS variants

To study the inhibitory effect of five ALS herbicide classes on the activity of ApALS and the herbicide-resistant variants, we produced and purified the corresponding recombinant proteins (Figure 1E). ALS activity was measured *in vitro* for all proteins in dose-response assays including five ALS herbicide classes represented by imazamox (IMA), thifensulfuron-methyl (THIF), florasulam (FLO), flucarbazone (FLU), and bispyribac-sodium (BIS) to determine their IC_50_ and selectivity profile (Table 1, Figure 2). The ApALS_WT enzyme was highly sensitive to all tested inhibitors, with IC50 values ranging from 0.03 µM (FLU) to 2.72 µM (IMA) (Figure 2, Table 1). ApALS_A282D maintained a sensitivity profile comparable to the WT across all herbicide classes (Figure 2, Table 1). In contrast, the other variants exhibited distinct resistance patterns depending on the amino acid change. ApALS_P197T showed a significant resistance for THIF (IC_50_ ≥ 18.26 µM) and FLU (IC_50_ ≥ 12.79 µM), moderate resistance to FLO (IC_50_ = 4.01 µM), while remaining sensitive to IMA and BIS (Figure 2, Table 1). These results confirm that plants harboring the ApALS_P197T substitution, are resistant to SUs and SCTs, but sensitive to IMIs as previously reported^20^. In turn, the W574L variant results in broad-spectrum resistance to all five herbicide classes (Figure 2, Table 1). Additionally, W574L confers also a significantly higher resistance to ALS-inhibitors than P197T with IC50 values reaching 1000-fold higher than the WT for some herbicides (Table 1). The broad-spectrum and high resistance pattern was also maintained in the double mutant ApALS_A282D_W574L (Figure 2, Table 1). Dose-response curves and IC50 values were similar to the single W574L variant with high resistance to FLO and FLU (>3000-fold and >7000-fold increases in IC50 relative to WT, respectively) (Figure 2, Table 1).

**Figure 2.**
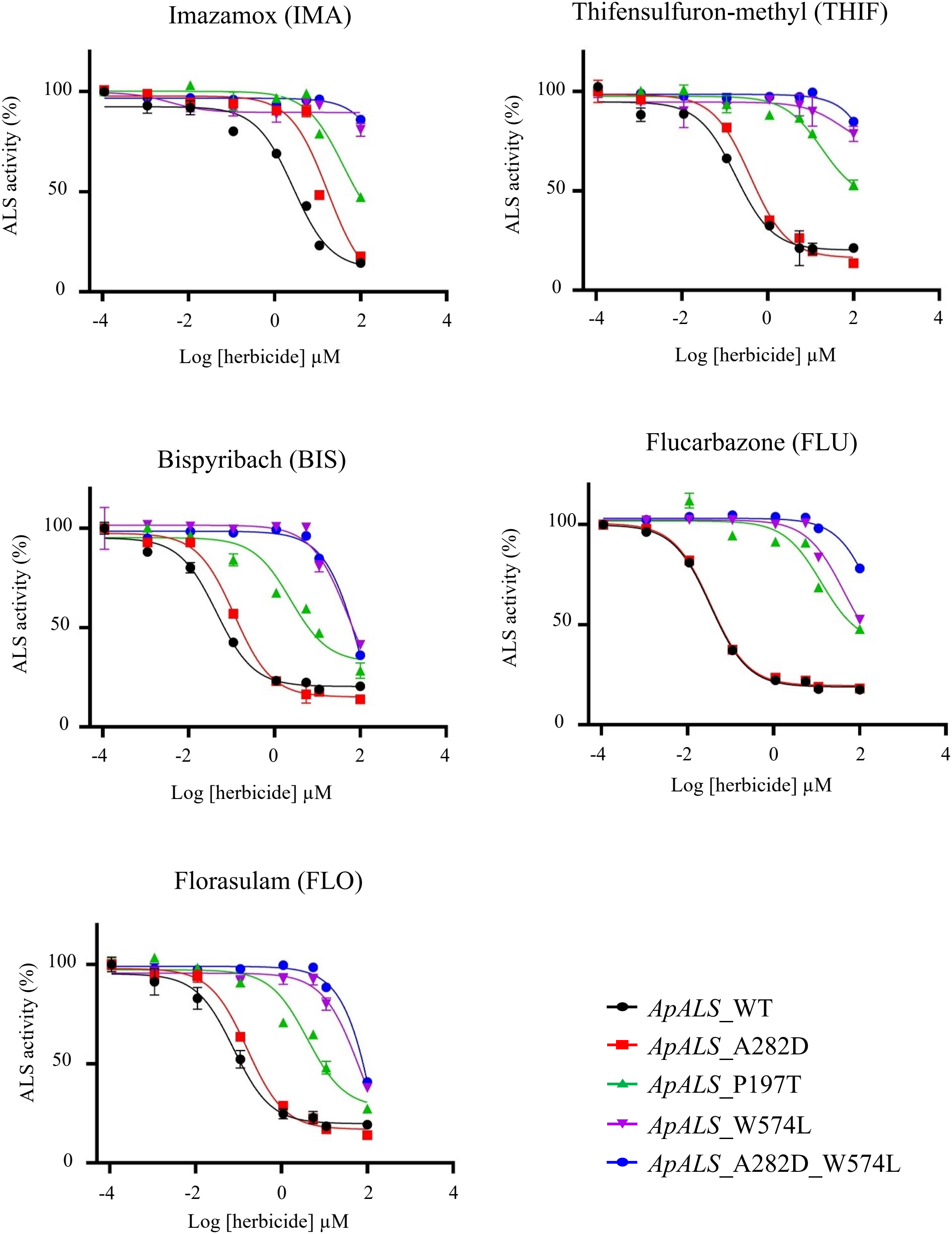
Inhibition of recombinant ApALS variants by five chemical classes of ALS-inhibiting herbicides. *In vitro* dose-response curves for imazamox (IMA), thifensulfuron-methyl (THIF), bispyribac-sodium (BIS), flucarbazone (FLU) and florasulam (FLO). ALS activity is expressed as a percentage of the activity of the same enzyme in the absence of herbicide and is plotted against the logarithm of the herbicide concentration (µM). Symbols and colors identifying each recombinant protein are defined in the key within the figure. Points are means ± SE of three technical replicates per concentration; curves are three-parameter logistic fits obtained with GraphPad Prism. ApALS_S653I is not shown because its basal activity was too low to generate a dose-response curve. The corresponding IC₅₀ values and resistance factors are given in Table 1.

**Table 1.** IC_50_ and RF of the different ApALS field resistant variants.

| **Recombinant ApALS** | **IMA<sup>a</sup>** |  | **THIF<sup>a</sup>** |  | **BIS<sup>a</sup>** |  | **FLO<sup>a</sup>** |  | **FLU<sup>a</sup>** |  |
|  | **IC<sub>50</sub><sup>b</sup> (µM)** | **R.F. <sup>c</sup>** | **IC<sub>50</sub><sup>b</sup> (µM)** | **R.F. <sup>c</sup>** | **IC<sub>50</sub><sup>b</sup> (µM)** | **R.F. <sup>c</sup>** | **IC<sub>50</sub><sup>b</sup> (µM)** | **R.F. <sup>c</sup>** | **IC<sub>50</sub><sup>b</sup> (µM)** | **R.F. <sup>c</sup>** |
|---|---|---|---|---|---|---|---|---|---|---|
| WT | 2.72 ± 1.13 | 1 | 0.18 ± 3.33 | 1 | 0.04 ± 1.52 | 1 | 0.08 ± 2 | 1 | 0.034 ± 0.42 | 1 |
| A282D | 17.25 ± 1.17 | 6 | 0.40 ± 2 | 2 | 0.12 ± 1.9 | 3 | 0.16 ± 1 | 2 | 0.034 ± 1.41 | 1 |
| P197T | 39.23 ± 1.11 | 14 | 18.26 ± 1.62 | 102 | 2.40 ± 1.78 | 54 | 4 ± 1.25 | 52 | 12.79 | 374 |
| W574L | > 3000 | >1300 | > 50 | > 250 | > 50 | > 1000 | > 60 | 904 | > 40 | > 1000 |
| A282D_W574L | > 5000 | >1500 | > 100 | > 500 | > 100 | > 2000 | > 200 | > 3000 | > 250 | > 7000 |
| S653I | n.d. | n.d. | n.d. | n.d. | n.d. | n.d. | n.d. | n.d. | n.d. | n.d. |

IC<sub>50</sub> values of the different ApALS recombinant proteins treated with five ALS-inhibiting herbicides. The IC<sub>50</sub> values are obtained by nonlinear regression and represent the average of at least two different measurements ± SE. Resistance factors (R.F.) were calculated as the ratio of IC<sub>50</sub> of the mutant versions over I<sub>50</sub> of the wild-type version ApALS\_WT.
**<sup>a</sup>** Abbreviations: IMA, Imazamox; THIF, Thifensulfuron-methyl; BIS, Bispyribach sodium; FLO, Florasulam; FLU, Flucarbazone; R.F., resistant factor.
**<sup>b</sup>** IC50 is the concentration of herbicide required to reduce the activity of an enzyme by 50% compared with the untreated/control condition.
**<sup>c</sup>** R.F. values represent the ratio of IC50 of resistant to susceptible enzyme (R.F.=IC50 WT / IC50 mutant).

### ApALS S653I severely impairs ALS activity

During the biochemical characterization of ApALS variants associated with resistance to ALS-inhibiting herbicides, we found that ApALS S653I displayed no detectable activity (Figure 3A). Under standard reaction conditions, ApALS S653I remained essentially inactive while ApALS_WT showed robust enzymatic activity (Figure 3A). Only when the concentration of ApALS S653I in the reaction was increased twenty-fold we could observe signs of residual activity, indicating that the S653I substitution causes a striking reduction in enzymatic activity (Fig3A). These results suggest that, although S653I was found in resistant populations of *A. palmeri*, this substitution imposes an unusually high catalytic cost on ALS activity.

**Figure 3.**
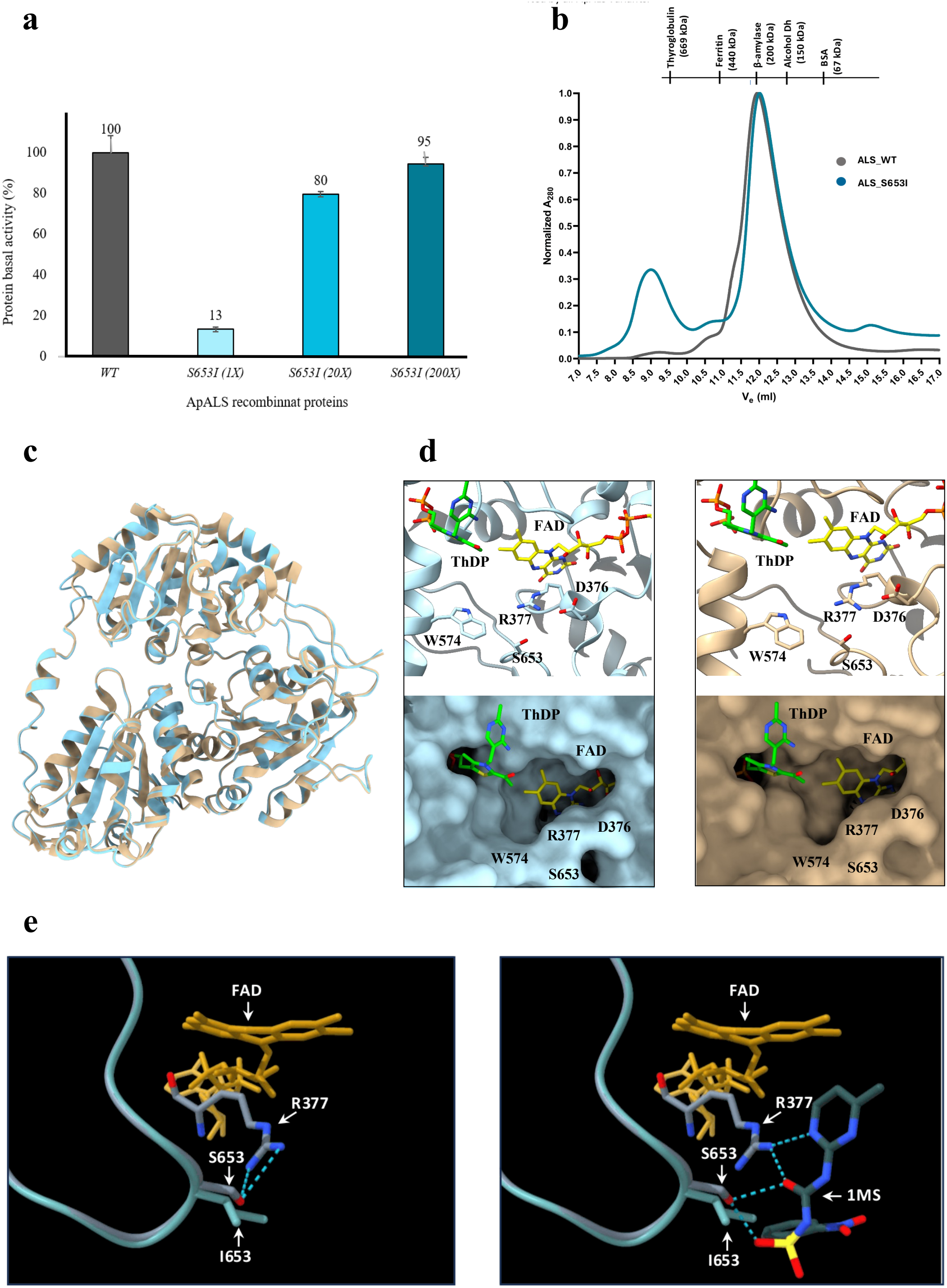
The S653I substitution abolishes ApALS catalytic activity without preventing oligomerization. (a) Basal activity of ApALS_S653I assayed at the standard enzyme concentration (1×) and at 20- and 200-fold higher enzyme concentration, expressed as a percentage of the activity of ApALS_WT (100%). Bars are means ± SD of three technical replicates. (b) Size-exclusion chromatography of ApALS_WT (grey) and ApALS_S653I (teal) on a Superdex 200 Increase 10/300 GL column; absorbance at 280 nm is normalized to the maximum of each profile and plotted against the elution volume (Vₑ). Elution volumes of the molecular mass standards thyroglobulin (669 kDa), ferritin (440 kDa), β-amylase (200 kDa), alcohol dehydrogenase (150 kDa) and bovine serum albumin (67 kDa) are indicated above the profiles. (c) Superposition of the *A. thaliana* ALS structure (AtALS; PDB 3E9Y, light blue) and the ApALS homology model (brown); the root-mean-square deviation between the two structures is 0.263 Å. (d) Close-up of the herbicide-binding site of AtALS (light blue, left) and of the ApALS model (brown, right), shown as cartoon with side chains as sticks (top) and as molecular surface (bottom). FAD (yellow), ThDP (green) and the conserved binding-site residues D376, R377, W574 and S653 are labelled. (e) Superposition of the active site of the ApALS_WT (grey) and ApALS_S653I (green) models in the absence (left) and in the presence (right) of monosulfuron (1MS). FAD is shown in orange and cyan dashed lines indicate hydrogen bonds involving residues 653 and/or R377.

Given that the catalytic site of ALS enzymes is formed upon protein oligomerization we asked whether ApALS_S653I variant prevents the correct folding and oligomerization needed for ALS activity. We performed Size Exclusion Chromatography (SEC) of ApALS_WT and ApALS_S653I purified proteins. Both ApALS proteins exhibited an elution profile with a main peak around 12 ml (Figure 3B). The fractions corresponding to this main peak were also the most yellowed fractions suggesting the presence of FAD and therefore the active protein fractions. Interestingly, the elution profile of ApALS S653I was comparable to that of wild-type ApALS, indicating that the S653I substitution does not prevent formation of the native oligomeric species (Figure 3B). Based on the elution profile of the protein standards used in these assays, the major peak would correspond to an oligomer of around 200 kDa. (Figure 3B). Given that the molecular mass of an ApALS monomer is approximately 70 kDa, as estimated by sequence analysis and SDS-PAGE, our SEC results indicate that both ApALS variants exist in a dimer–tetramer equilibrium.

To further understand the impact of the ApALS_S653I variant on ALS activity we modelled the ApALS protein structure using Swiss Model ^47^. We used *Arabidopsis thaliana* AtALS coordinates (PDB 3E9Y) as a reference and confirmed the quality of the ApALS model by structural assessment and qualitative model energy analysis provided by the swiss-model server ^48^ (Supp Figure 1, Supp Table 1). Structural comparison of the ApALS model to the AtALS experimental structure, revealed substantial overlap among each structure (Figure 3C) with a root-mean-square deviation (RMSD) of 0.263 angstroms, as expected from the high degree of sequence homology of these two proteins. We first compared the apo-structure of AtALS and the ApALS model (Figure 3C,D) confirming that the amino acid residues in the binding pocket of ALS-inhibitor herbicides are conserved among plant ALS enzymes^14^. In the apo form, S653 is forming a hydrogen bond with R377 (Figure 3E). This interaction seems to be important in the positioning of FAD nearby residues affecting the conformation of the cofactor (Garcia et al., 2017). The change of S653 by an isoleucine (a larger and hydrophobic residue) prevents the formation of the hydrogen bond with R377 in and this could influence the FAD-mediated catalysis (Figure 3E) which in turn would explain the reduced activity in ApALS-S653I variant. Therefore, our results suggest that S653I produces a marked reduction in ALS activity due to alterations in the catalytic pocket rather than preventing ApALS oligomerization.

### Analysis of herbicide binding to ApALS by ligand docking

ALS herbicides reduce enzymatic activity by blocking a channel necessary for substrate access to the active site. Overall, the residues of the herbicide binding site reported for *A. thaliana,* P197, D376, R377, W574 and S653 are located at the same corresponding positions in the ApALS access tunnel (Figure 3D) indicating a conserved binding mechanism^14,20,26,44^.

All the herbicides examined, spanning five chemical families, bind W574 trough a π-π stacking interaction and most of them engage R377, either through a hydrogen bond, a π-cation interaction or a salt bridge depending on the compound (Figure 4). This core network of interactions is complemented by contacts with other polar residues of the cavity, R377, K256, Q207 and S653, which are engaged in a different way by each chemical family (Figure 4).

**Figure 4.**
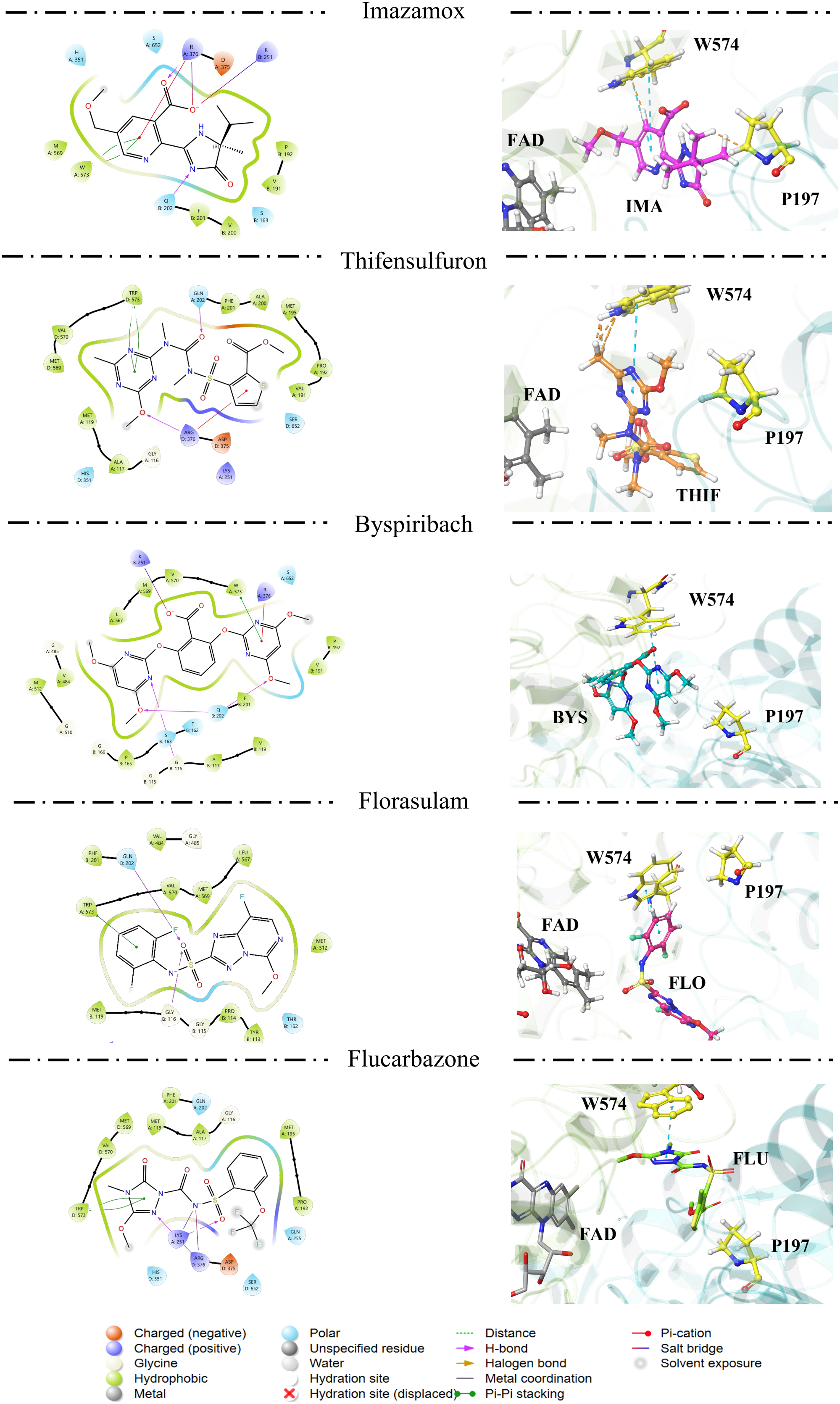
Predicted binding mode of five classes of ALS-inhibiting herbicides in the ApALS access channel. For each herbicide (imazamox (IMA), thifensulfuron-methyl (THIF), bispyribac-sodium (BIS), florasulam (FLO) and flucarbazone (FLU), the two-dimensional ligand-interaction diagram of the best-scoring docking pose (left) and the corresponding three-dimensional view of the herbicide-binding pocket (right) are shown. In the 3D panels the herbicide, the cofactor FAD and residues W574 and P197 are labelled, and polar contacts are drawn as dashed lines. Interaction types and residue classes are defined in the key at the bottom of the figure. Docking was performed with Glide (Schrödinger).

IMA binds to ApALS through a π-π stacking interaction with W574 and a salt bridge between its carboxylate group and K256 (Figure 4A). IMA is the compound with the lowest number of interactions, and we could not observe any polar contact with R377 in contrast to the other herbicides analyzed (Figure 4).

THIF forms a hydrogen bond with R377 and a π-cation interaction between R377 and its thiophene ring in addition to the π-π stacking with W574. In also forms an additional hydrogen bond with Q207 (Figure 4B). THIF is the only herbicide that interacts with Q207 and also the only one that does not contact K256.

Similarly, FLU binds W574 through the same π-π stacking interaction and forms two hydrogen bonds with K256, and salt bridges with both K256 and R377 (Figure 4).

In the FLO analysis we found the most extensive polar network of the series. Besides the π-π stacking with W574, its sulfonyl group accepts hydrogen bonds from K256 and S653, and forms a salt bridge with K256. In addition, R377 also interacts with FLO by a hydrogen bond and establishes a π-cation interaction with the difluorophenyl ring (Figure 4). In particular, S653 is contacted by FLO only.

Finally, in BIS the π-π stacking with W574 is complemented by a hydrogen bond with R377 and salt bridges with both R377 and K256 (Figure 4).

In all the docked herbicides we observed a comparable hydrophobic environment surrounding the ligand, which includes A122, M124, P197, M200, F206, M570 and V571, in addition to W574 itself (Figure 4).

## DISCUSSION

Mutations in the *ALS* gene are the most common mechanisms of resistance to ALS-inhibitors in various weed species, including A. palmeri ^24,29^. Although ALS mutations confer a significant adaptation in agroecosystems under high herbicide selection, they remain rare in unselected environments ^21,49^. A deeper biochemical understanding of the ALS versions identified in field herbicide resistant weed populations is needed to further understand herbicide resistance and elucidate appropriate control strategies.

We started by confirming that the WT version of ApALS enzyme was inhibited by five different herbicides with IC_50_ values in line with previous studies made on recombinant ALS protein and protein extract from plant tissues ^14,45,50–52^. Next, we characterized five different protein variants found in European ALS-herbicide resistant populations of *A. palmeri*.

The variant ApALS_A282D has been found alone in resistant biotypes of *A. palmeri*, and in combination with other characterized mutations ^43^. For this reason, it has been considered as a potential new resistant mutation, but its contribution in conferring herbicide resistance is still puzzling ^45,53^. The ApALS_A282D protein showed a level of sensitivity comparable to the WT, following the same trend across the five ALS-inhibitor herbicide classes, in agreement with previous studies ^52^. Our results confirm that A282D has a very low effect on herbicide resistance *in vitro* ^52^. This is consistent with the position of the residue, since A282 is located far from the catalytic pocket and does not contact any of the herbicides in our docking poses (Figure 1C, Figure 4). We speculate that any resistance previously observed in plants carrying A282D is more likely attributable to other well-characterized mutations present in the same population in combination with A282D, such as P197S or W574L ^52,53^. Finally, the low frequency of reported resistant *A. palmeri* plants carrying A282D, reinforce the idea that this mutation alone is insufficient to provide resistance to ALS-inhibiting herbicides in plants. Whether this amino acid change is compensating for additional mutations to increase enzyme activity and reduce fitness-cost is an interesting topic worth exploring in future works.

Eight different amino acid substitutions at codon P197 have been found to confer herbicide resistance and are widely reported in different resistant weed species including *A. palmeri* ^29,42,43,54,55^. Generally, mutations at codon P197 are known to confer high resistance to SUs herbicides and low to IMIs ^24,29,56,57^, but the response to TPs, PYBs, and SCTs are still not well understood. The IC_50_ values shown by ApALS_P197T confirmed that this mutation has a strong inhibition effect to THIF and low to IMA, as described for other mutations at this amino acid ^20,29,58^. Our data also showed that this mutation conferred high resistance to FLU, moderate to FLO and low to BIS. This is the first report to show how the P197T mutation in *A. palmeri* ALS affects the enzyme response to TPs, PYBs and SCTs herbicides *in vitro*.

P197 is located at the end of an α-helix positioned at the entrance to the active-site access tunnel, close to the herbicides binding sites (Figure 1D and Figure 4). Proline is a unique amino acid containing a pyrrolidine ring which produces a rigid structure limiting the flexibility of the protein backbone. This amino acid is crucial for maintaining the shape of the herbicide-binding pocket and it allows to accommodate herbicide molecules allowing the interaction with ALS ^59^. A substitution of proline with threonine, which has a hydroxyl group and a more flexible side chain ^60^, increases structural flexibility, potentially altering the conformation of the herbicide-binding site. The *in vitro* dose-response results support these structural changes. P197T exhibited the highest resistance to THIF and FLU, two herbicides with low flexibility and longer linkers. Because of their structural characteristics, THIF and FLU may be more susceptible to alterations in the access tunnel, potentially explaining their decreased effectiveness against P197T mutation. Conversely, ApALS P197T remains sensitive to IMA, FLO, and BIS which might be attributed to their more flexible structures and shorter linkers. Additionally, besides reducing herbicide binding, the P197L and P197T substitutions abolish the time-dependent accumulative inhibition produced by ALS-inhibitors except for bispyribac and imazaquin (Lonhienne et al. 2022). These two compounds belong to the two chemical families to which ApALS_P197T remains sensitive in our assays, so the selectivity that we found reproduces the reported pattern. (Garcia et al. 2017; Lonhienne et al. 2022).

W574L is the most characterized mutation which confers high and cross resistance to all the five different classes of ALS-inhibitors in different weed species ^20,27,29,43,52,56,61^. This residue is important to define the shape of the active-site channel, influencing the interaction between herbicide and ALS protein. Moreover, of tryptophan indole ring at position 574 forms π-π interactions with the aromatic rings present in ALS-inhibiting herbicides, including those used in this study ^20^. When W574 is replaced with a leucine (W574L), the aromatic indole ring is lost, eliminating the possibility of π-π interactions. Leucine side chain is smaller and lacks the planar structure of tryptophan to create this key interaction with herbicides ^14^.

Our docking analysis offers an explanation for the broad-spectrum resistance provided by W574L to the five chemical classes, since the π-π stacking with W574 is the only interaction that the five herbicides share (Figure 4). The equivalent substitution in a wide range of weed species confers resistance to all ALS-inhibitor families, in agreement with our results ^20,52^. The high frequency of W574L across different resistant weed species underscores its success in herbicide selected environments retaining sufficient catalytic activity for plant survival.

Finally, for the ApALS_S653I variant, besides obtaining a high-quality and quantity of purified protein, we could not detect any activity under standard reaction conditions. Only when we used 10 to 20 times more protein, we could observe some evidence of activity. The SEC analysis demonstrated that ApALS_S653I exhibited similar oligomerization states that the wt enzyme, suggesting that the overall protein fold is preserved in this variant (Figure 3B). Structural comparison of the WT and S653I protein models (Figure 3E) revealed that, in contrast to S653 in the WT protein, I653 cannot establish interactions with either R377 or monosulfuron because its hydrophobic side chain is unable to form hydrogen bonds. Consistent with this, the S653T variant, which retains the ability to form this bond, showed a K_M_ for pyruvate similar to that of the WT protein ^20^. The loss of this hydrogen bond would displace R377 and the adjacent residues M351 and H352, which together shape the conformation of FAD ^14^, thereby causing a severe reduction in enzyme activity. While fitness costs associated with mutations at codon S653 have yet to be analyzed in weed species, a previous study on *A. thaliana* indicate that mutation S653N does not have a negative effect on seed germination and plant growth ^62^. However, since the effect of the S653I substitution is much stronger than S653N, further studies would be necessary to elucidate the effect of this mutation in *A. palmeri* reproductive success.

The activity results for ApASL_S653I may bring an explanation of the low frequency of this mutation in natural weed populations. Besides *A. palmeri*, the S653I substitution has only been identified in *Setaria viridis* ^42,63^. The lower frequency of this mutation among different weed species could be explained by the activity results obtained in this study. Finally, other substitutions at this amino acid, such as S653T and S653N, are more widespread, and have been documented in nine different weed species, including *A. palmeri* ^64–68^. This suggests that the S653I substitution could have a more detrimental impact on enzyme activity and, consequently, on plant physiology, while the more frequent S653T and S653N mutations likely have milder effects.

In summary, this study provides a detailed biochemical and structural characterization of key ALS mutations found in field populations of *Amaranthus palmeri*, a highly aggressive and herbicide-resistant weed species. Through recombinant expression, enzymatic assays, and herbicide dose-response experiments, we have shown that specific point mutations, particularly W574L, P197T, and the double mutation A282D_W574L, can confer varying levels of resistance to multiple ALS-inhibiting herbicides. While some mutations, such as A282D, appear to have minimal impact on herbicide sensitivity when present alone, others, like S653I, may severely impair catalytic activity, suggesting potential fitness costs that could limit their occurrence in natural populations. Structural modeling and molecular docking further supported these findings by illustrating herbicide selectivity residues in the ALS active site. Altogether, this work increases our understanding on herbicide resistance selectivity in *A. palmeri.* to contribute towards more effective and sustainable weed management strategies.

