## Supplementary Information for "Herbicide-binding determinants of *Amaranthus palmeri* ALS explain the selectivity of field resistance mutations"

### Contents

1. **Protein extraction and purification methods……………………………….3**
2. **Structural modelling and docking of ApALS proteins……………………..4**
3. **In vitro dose-response with ALS-inhibiting herbicides…………………….6**
4. **References……………………………………………………………………..6**
5. **Table S1: Validation metrics of ApALS structural model variants ……….7**
6. **Table S2: Primer details ……………………………………………………..7**
7. **Figure S1: Ramachandran plots of ApALS structural model variants ..….8**

### 1. Protein extraction and purification methods

pETM11/ApALS_WT, and the mutant versions pETM11/ApALS_P197T, pETM11/ApALS_W574L, pETM11/ApALS_A282D, pETM11/ApALS_S653I and pETM11/ApALS_A282D_W574L were transformed in Rosetta2 cells for protein purification. Amino acid number referred to *Arabidopsis thaliana* ALS sequence (PDB: 3E9Y ^41^). Overnight cultures were diluted 1:100 into 500 mL of Terrific Broth (TB) medium (Ausubel *et al.*, 1988; Sambrook *et al.*, 1989) the respective antibiotics and grown in a shaker at 180 rpm and 30°C until the culture reached an optical density at 600 nm of 0.6. Protein expression was then induced with 100 μM isopropyl β-D-1-thiogalactopyranoside (IPTG), and the cultures were incubated at 16°C. After 16 h, the cultures were centrifuged at 4500 G for 20 min at 4°C.

The resulting pellets were resuspended in Binding buffer containing: 50 mM Tris-HCl pH 8.0, 10 mM MgCl2, 150 mM NaCl, 10 mM Imidazole, 1 mM DTT, 10 % Glycerol. Subsequently, the resuspended pellets were subjected to three consecutive frost/defrost steps at -80°C to facilitate cell lysis, which was performed by sonication (10 pulses for 10 sec at 80% duty cycle followed by 30 sec pause at 4C°). The lysed supernatant was centrifuged at 40000 Gfor 30 min at 4°C and filtered through 2 layers of Miracloth. Protein purification was performed using affinity chromatography with gravity columns. Each supernatant was loaded onto a column with 500 μL of Nickel NTA agarose beads (Qiagen™ Ni-NTA Agarose, Qiagen), which had been pre-equilibrated with at least 10 column volumes (CV) of Binding buffer. The lysate was rotated with the beads for one hour at 4°C to enhance the retention capacity.

The protein extract was let flow through. The beads were washed to remove nonspecific binding to the beads using 30 CV of Wash buffer (pH 8) containing: 50 mM Tris-HCl pH 8.0, 10 mM MgCl2, 150 mM NaCl, 30 mM Imidazole, 1 mM DTT, 20 % Glycerol. Finally, the elution buffer was pipetted onto each column in 10 fractions of 250 μL each containing 50 mM Tris-HCl pH 8.0, 10 mM MgCl2, 150 mM NaCl, 250 mM Imidazole, 2.5 mM DTT, 20 % Glycerol. The collected fractions were quantified using NanoDrop ND-1000 (Abs 280 nm), using the molecular mass and the extinction coefficient of each protein and the integrity and size of the purified proteins were verified using SDS-PAGE gel electrophoresis followed by Coomasie staining. Based on the data obtained, fractions with the highest protein content were pooled together and stored at -80°C.

### 2. Structural modelling and docking of ApALS proteins

The amino acid sequence of *ApALS* (*A. palmeri* ALS) (GenBank: ASL69937.1) was used to generate three-dimensional (3D) homodimer models of wild-type and mutant variants via the SWISS-MODEL server ^1,2^. Models of the wild-type (WT) and ApALS variant S653I were obtained by comparative modeling using *A. thaliana* ALS structure complexed with the herbicide monosulfuron (PDB ID: 3E9Y) as template. The quality of the resulting models was validated using SWISS-MODEL structure assessment metrics, including QMEAN Z-scores and comparison with non-redundant PDB structures to ensure structural reliability. The 3D models were generated using the Swiss-Prot Program Server and further processed in ChimeraX by keeping removing the ligand and cofactors from one of the monomers.

The Schrödinger Release 2024-2 software package (Schrödinger, LLC, New York, NY, 2024) was used to prepare all molecular docking structures. Protein models were prepared using the Schrödinger Protein Preparation Workflow by filling in missing side chains, optimizing the H-bond network, and performing a restrained minimization with the OPLS4 force field to a convergence threshold of 0.30 Å RMSD and removed non-essential water molecules. The docking simulations of wild-type ApALS in complex with the five herbicides (imazamox, thifensulfuron-methyl, thiencarbazone, byspiribach-Na and florasulam) were performed in Maestro (Schrodinger release 2024-4).

Ligand structures were prepared using LigPrep (Schrödinger) with the OPLS4 force field to generate 3D conformations, including the search for tautomers and the determination of ionization states at pH 7.0 ± 2.0 using Epik. The active site center was defined as the location of the original inhibitor. The search radius was set to 10 Å. The best poses were chosen from ten different output files, and the decision was combined with the best docking score (<-4.500). The coordinates of Monosulfuron bound to ApALS models were used as centroid during the Receptor Grid Generation and Glide Standard Precision was used for docking simulations (Schrödinger Release 2024-4).

### 3. In vitro dose response with ALS-inhibitors

The enzyme activity was evaluated using the colorimetric method of Westerfeld^45^ with some differences. The assay was conducted preparing a 100 µL reaction mix, containing 79 µL of Reagent mix (consisting of 200 mM Sodium Phosphate Buffer, 20 mM MgCl_2_, 200 mM Pyruvate, 2 mM ThDP and 200 µM FAD) and 20 µL of Protein mix (containing 0.5 µM protein final), and 1µL of herbicide. Initially, Reagent and Protein mixes were combined and incubated at 30°C for 15 min. Subsequently, the mixture (99 µL) was pipetted into a 96-well plate, previously loaded with 1 µL of herbicide at a specific concentration, reaching a final volume of 100 µL.

The final mix was incubated at 30°C and, and after 35 min, the acetolactate formed in each reaction was converted to acetoin by adding 10 µL of 10% H_2_SO_4_, followed by an incubation at 60°C. Acetolactate is the precursor of acetoin which is also a more stable compound. After 15 min, half of the mixture was transferred into a new plate containing a mix of 50 µL of α-Naphthol (5% w/v) and 50 µL of Creatine (0.5% w/v), followed by incubation at 60°C for 15 min. α-Naphthol and Creatine produce a colored complex with acetoin, enabling the colorimetric detection and measurement of ALS enzyme activity. A final incubation at room temperature for 20 min was conducted before measuring the absorbance of acetoin at 525 nm. The herbicide (imazamox, thifensulfuron-methyl, flucarbazone, byspiribach-Na and florasulam) concentration required to reduce enzyme activity by 50% (IC_50_) was estimated by fitting the data to a sigmoidal three-parametric logistic curve (Y=Bottom + (Top-Bottom)/(1+10^(X-LogIC_50_)) using GraphPad Prism 10.20.1. For each recombinant ApALS, at least two independent experiments were conducted using three technical replicates each at every concentration of herbicide tested.

**Supplementary Information Table 1.** **Validation metrics of ApALS structural model variants**

| **Model** | **Sequence identity** | **QMEANDisCo score** | **Molprobity score** | **Clash score** |
| --- | --- | --- | --- | --- |
| Wild-type | 82.82 % | 0.87 ± 0.05 | 0.94 | 0.93 |
| S653I | 82.65 % | 0.86 ± 0.05 | 0.93 | 0.77 |

Different metrics were obtained in the Swiss-Model structural assessment and qualitative model energy analysis ^45^.

**Supplementary Information Table 2.** **Primer details**

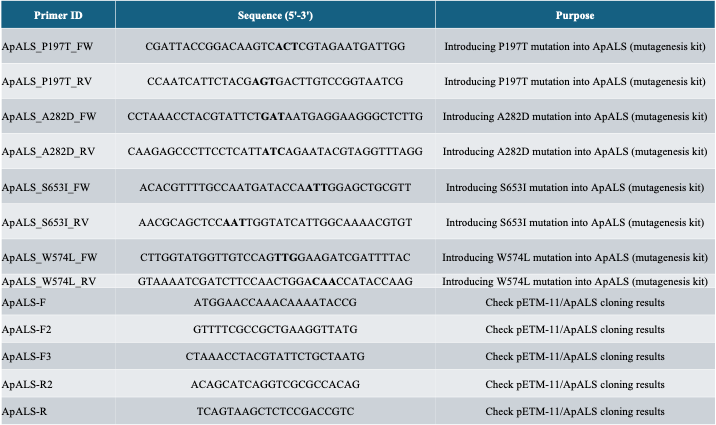

**Supplementary Information, Figure 1. Ramachandran plots of ApALS structural model variants**

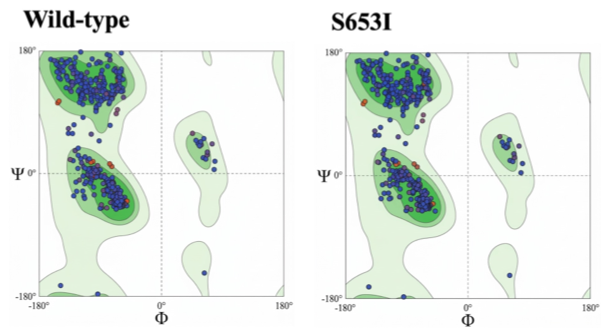

Ramachandran plots were obtained in the Swiss-Model structural assessment and qualitative model energy analysis ^45^.
